# PEAR: Phylogeny Embedding and Approximate Representation for visualising large collections of phylogenetic trees

**DOI:** 10.64898/2026.12.19.775485

**Authors:** Andrea Rubbi, Nicola De Maio, Alicja W. Wojciechowska, Isabel M. Haubro-Suppanz, Christophe Dessimoz, Lukas Weilguny, Samuel Martin, Claudia C. Weber, Nick Goldman

**Affiliations:** European Molecular Biology Laboratory, European Bioinformatics Institute (EMBL-EBI), Wellcome Genome Campus, Hinxton, Cambridge CB10 1SD, UK; MRC Toxicology Unit, Cambridge CB2 1QR, UK; Department of Biomedical Engineering, Wrocław University of Science and Technology, 50-370 Wrocław, Poland; Department of Computational Biology, University of Lausanne, 1015 Lausanne, Switzerland; Swiss Institute of Bioinformatics, 1015 Lausanne, Switzerland

**Author notes:** Department of Applied Mathematics and Theoretical Physics, University of Cambridge, Cambridge CB3 0WA, UK. Université Paris-Saclay, INRAE, MGP, 78350 Jouy-en-Josas, France. Department of Bioinformatics and Genetics, Swedish Museum of Natural History, 104 05 Stockholm, Sweden (Claudia C. Weber).

## Abstract

**Motivation:** Behind a typical published phylogeny lie thousands of other trees, such as the posterior sample of a Markov chain Monte Carlo run, the intermediate trees of a maximum-likelihood search, the bootstrap replicates, or the locus trees underlying a species tree. Whether these trees agree, and how a search or chain moved through tree space to reach them, is usually only judged from a few summary statistics, because inspecting thousands of trees, each potentially relating thousands of taxa, does not scale as modern data sets continue to grow.

**Results:** To address this problem, we introduce PEAR, a new tool for computing and visualising tree-distance metrics across large collections of phylogenies. PEAR can compute different dissimilarity metrics using efficient algorithms and represent them as embeddings in low-dimensional space through interactive plots. We illustrate the application of PEAR to different common phylogenetic analyses, benchmark its time and memory efficiency against similar open-source workflows, and demonstrate that it is the fastest and most comprehensive tool for such analyses.

**Availability:** PEAR is available on GitHub at https://github.com/AndreaRubbi/Pear-EBI and on PyPI at https://pypi.org/project/pear-ebi/, with an archived version on Zenodo at https://doi.org/10.5281/zenodo.25299944.

## 1 Introduction

Phylogenetic inference methods often evaluate many trees, including initial and intermediate candidates that are not the methods’ main results and final estimates, reported as a single tree or a collection of trees. In maximum-likelihood (ML) estimation, examining the trees evaluated during the search process can be informative for efficient, accurate algorithm design. Comparing the ML tree with a set of bootstrap trees — possibly repeated over multiple genetic loci — helps assess the robustness of inferences. In Bayesian Markov chain Monte Carlo (MCMC) methods, very large collections of trees are commonly created to infer credible sets of plausible phylogenies. In multilocus species tree reconstruction, trees inferred from hundreds or thousands of loci can differ from one another and from the species tree through incomplete lineage sorting, gene duplication and loss, horizontal transfer, or estimation error. However, a direct visual comparison of a set of many trees is not possible, and comparing a subset of just a few trees is rather uninformative. Analysis of large collections requires an effective way to represent many trees as points in a low-dimensional space. Without this, problems such as searches stuck at different local optima, MCMC runs confined to different regions of tree space, or loci that support conflicting topologies can go unnoticed.

As previously demonstrated (e.g. Amenta and Klingner 2002, Everson 2015), we can compute dissimilarity metrics between all pairs of trees, obtaining a set of distances that define the relationships between them in an abstract high-dimensional ‘tree space’. To allow for easy visual interpretation, the trees’ high-dimensional coordinates have to be embedded in a lower-dimensional space in a way that approximately maintains the original distances. A common approach is Principal Coordinate Analysis (PCoA), which reduces the dimensionality of the data while preserving the main linear dissimilarity between points (Cox and Cox 2008, van der Maaten *et al*. 2009; note that Principal Component Analysis is not directly applicable because our input matrix consists not of points in a high-dimensional feature space, but rather of a matrix of pairwise distances). This allows us to check specific features of the distribution of points (trees), which can be indicative of biologically or statistically relevant properties of the collection. For example, we might check whether an MCMC run has converged to a stable posterior distribution, or whether multiple runs are asymptotically consistent. Other applications where one might want to analyse the relationships between different trees include studies of new phylogenetic inference methodologies (Gosselin *et al*. 2022), comparisons of different inference methods (Zhu *et al*. 2019), or considering different genes or coding regions (Van Damme *et al*. 2022), and analyses of perturbations of phylogenetic models upon discovering new biological evidence (Koch and Parry 2020). Further examples are described by Brown *et al*. (2020).

Although there have been various implementations of methods that allow computation of distances between trees, their embedding in a lower-dimensional space, and visualisation of the results (e.g. Amenta and Klingner 2002, Huang *et al*. 2016, Jombart *et al*. 2017, Warren *et al*. 2017, Smith 2022), there is no software or library that provides a unified, adaptable, and efficient solution for all these tasks. In this paper, we present PEAR (Phylogeny Embedding and Approximate Representation), a new tool for the analysis and visualisation of large collections of phylogenetic trees. PEAR computes an *N × N* distance matrix comprising all *N* (*N −* 1)*/*2 pairwise comparisons among a set of *N* trees sharing the same tip labels, offering a variety of metrics on phylogenies, and embeds it in a lower-dimensional space, with choice among a variety of embedding methods. This results in one vector of coordinates per tree, which summarise its relationships with the other trees in the set. PEAR can then be used to visualise the embeddings, offering the possibility to interactively select distinctive features and to display associated tree metadata. It can also compute statistics to assess the quality of the embedding.

Compared to other currently available software and libraries, PEAR is the most time- and memory-efficient and most complete framework for this kind of analysis. PEAR’s speed comes from optimisations specific to embedding and visualising large tree collections. By default, Robinson–Foulds distances (Robinson and Foulds 1981) are computed with HashRF (Sul and Williams 2007), which hashes the bipartitions of every tree once and accumulates shared bipartitions for all pairs of trees together, instead of comparing trees one pair at a time. For smaller collections, PEAR also offers a parallelised implementation of Day’s algorithm (Day 1985), which prepares each tree once as a reference, compares it with all subsequent trees in time linear in the number of tips, and spreads this work across available cores. Where possible, the embedding methods used compute only the leading coordinates needed for plotting, instead of a full embedding (e.g. the full eigendecomposition of the distance matrix) which is more costly.

To highlight PEAR’s versatility, we study three sets of trees generated using realistic phylogenetic scenarios. We analyse the outputs of different runs of BEAST (Drummond and Rambaut 2007), software that performs MCMC phylogenetic analyses, to check for asymptotic convergence to a common posterior distribution over phylogenies. We compare the trajectories of intermediate and final trees of ML estimations derived from different starting trees using MAPLE (De Maio *et al*. 2023), software for finding ML trees for pandemic-scale data sets. Finally, we compare ML and bootstrap trees inferred from different mammalian genomic loci using RAxML (Stamatakis 2014), another program designed for rapid inference of large phylogenies.

## 2 Methods

### 2.1 PEAR program

PEAR can be used as a simple command-line software (in interactive or batch mode) to analyse collections of phylogenetic trees. A collection comprises one or more sets of trees; tree sets can be specified either as individual files containing trees in standard Newick format or via the folders containing them. Within each set and collection, PEAR preserves the order of the trees and this is subsequently used as the index for distance metric computations, embeddings, and plots. Users can supplement the interactive and batch modes with a TOML file (Preston-Werner 2021) to configure additional options. The following distance metric methods are available:

- HashRF by Sul and Williams (2007): this algorithm can be used to efficiently compute weighted or unweighted Robinson-Foulds (RF) distances (Robinson and Foulds 1981) of large collections of trees. This is the distance metric used by default.
- RF distances with Day’s algorithm (Day 1985): PEAR’s own parallelised version of Day’s algorithm, which is faster than HashRF on small collections and linear with respect to the number of species in the trees. We provide a bespoke implementation of unweighted RF distances, smart_RF, that is suitable for situations where branches of near-zero length are present and should be considered multifurcations. This method thus provides a more appropriate metric when the topologies contain many branches of this kind (i.e. considering branches of length below a given threshold as absent from the tree; such branches occur in the output of popular ML methods which estimate binary trees with a minimum branch length and can contain many short branches in place of explicit multifurcations: Price *et al*. (2010), Stamatakis (2014), Wong *et al*. (2026); and see also De Maio *et al*. (2023)).
- quartet and triplet distances using tqDist by Sand *et al*. (2014): these distance metrics take into account the triplet or quartet similarities between trees instead of just bipartitions, and have been argued to be preferable to the RF distance (Smith 2022).

The resulting distance matrix can be embedded in low-dimensional space using different algorithms implemented in the scikit-learn and scikit-bio Python libraries (Pedregosa *et al*. 2011, Aton *et al*. 2026):

- PCoA (Gower 1966): provides an intuitive representation of the trees in a reduced space, maintaining long-range linearities.
- t-SNE (t-Distributed Stochastic Neighbor Embedding; van der Maaten and Hinton 2008): potentially useful where grouping and clustering of the trees is of interest.
- LLE (Locally Linear Embedding; Roweis and Saul 2000): this targets the preservation of short-range linearities better while reducing artefacts on the long-range distances. However, if the data represent sequential trees following a trajectory, the relationship could be misrepresented (Roweis and Saul 2000, Xiong *et al*. 2011).
- Isomap (Tenenbaum *et al*. 2000): similar to LLE, aims to find a better solution for complex arrangements of points in space, preserving the geodesic distances of close points in space. It suffers the same limitations described for LLE.

The need for a broad range of metrics and embedding methods has been extensively demonstrated and described by Smith (2022); readers are referred to that paper for discussion of choices appropriate for different goals.

PEAR provides measures to assess the quality of the embeddings. For PCoA (Gower 1966), the explained variance is computed. For other embeddings, Pearson’s correlation of the lower-dimensional distances with the distances in the original distance matrix is reported (Smith 2022). Additionally, PEAR can assess the preservation of the spatial structure of the points by computing the trustworthiness and continuity of the embedding (Smith 2022). As noted by Stasis *et al*. (2016), high trustworthiness indicates that points that are distant in the original space remain distant in the embedding space, with no false neighbours introduced; while continuity measures the extent to which original clusters of data points are preserved by finding sample points that are close in the low-dimensional space, but not in the high-dimensional plane. PEAR uses pyDRMetrics (Zhang *et al*. 2021) to compute these measures.

PEAR can be used to visualise the embedded trees plotted against their coordinate axes in two (2D) or three dimensions (3D). PEAR allows specific features in the metadata to be selected and used to colour trees or assign group membership. Quantitative metadata features may be plotted on the *z*-axis against the 2D (*x, y*) coordinates of trees to create an alternative 3D plot. Examples of these plots are presented below. Moreover, it is possible to highlight specific trees (e.g. an ML tree highlighted amongst its bootstrap trees) by identifying their indices in the input data file. PEAR’s interactive visualisation provides widgets to show or hide specific subsets of trees or a trajectory between points (e.g. for ordered trees from searches or MCMC runs), to select the metadata feature used to colour points, and to save the graph to file. For 2D representations it is also possible to view a contour plot to show the regional density of trees in the plot, and to include histograms of the marginal distributions.

### 2.2 PEAR library

PEAR’s software is built on a Python library composed of modular operative components. The core of the library comprises the tree_set class, where Newick trees can be stored by specifying their file paths, and the set_collection class, in which multiple sets can be combined in order to be analysed simultaneously. These objects can be used in Python scripts to perform the analyses described in the previous sections; the purpose of this library implementation is to enable the user to build more complex analyses, as illustrated below.

### 2.3 Example data sets

We illustrate the use of PEAR by analysing the output of some common tools for phylogenetic tree inference. In all cases we use the default distance algorithm (RF distances computed using HashRF). This does not put a minimum branch length threshold on branches, so splits determined by very short branches that may represent multifurcations are still counted. First, we assessed convergence towards a common topological posterior distribution for phylogenies from different MCMC runs performed with BEAST (Drummond and Rambaut 2007) given a nucleotide sequence alignment of 1,000 SARS-CoV-2 genomes. We performed multiple runs with the same starting tree and parameters but different random seeds. One longer run consisted of 10,000,000 steps; three others consisted of 1,000,000 steps each. All runs were then downsampled to give sets of 1,001 trees each, retaining the burn-in period for illustrative purposes.

Second, we studied ML tree search using MAPLE, applied to a data set composed of 5,000 simulated SARS-CoV-2 genomes (De Maio *et al*. 2023). We ran MAPLE four times, with different starting trees estimated using several rapid inference methods: two neighbour joining variants, parsimony, and MAPLE’s stepwise-addition likelihood-based method.

Third, we performed ML tree estimation and bootstrap analysis on six mammalian genome sequence alignments drawn from the Ensembl Compara (v108) database (Martin *et al*. 2023). We selected protein-coding regions with homologues in the largest possible number (89) of mammalian genomes represented in Compara. We conducted rapid ML search and bootstrap analyses with RAxML (Stamatakis 2014), using its ability to dynamically update the bootstrap stopping criterion (Pattengale *et al*. 2010). In total, we analysed 3,006 trees: one ML and 400–600 bootstrap trees per locus.

The tree sets used in each of our examples are available from the examples_tree_sets directory of the PEAR code repository and are described further in the tutorials and examples there.

### 2.4. Benchmarking

PEAR is the only currently supported software and library specifically developed for the fast computation, embedding and representation of large collections of large phylogenetic trees. We assessed the following other tools designed for similar applications, to determine whether PEAR was competitive for this kind of analysis: TreeSetViz (Amenta and Klingner 2002, implemented in Mesquite, Maddison and Maddison 2026); TreeScaper (Huang *et al*. 2016); TreeSpace (Jombart *et al*. 2017); RWTY (Warren *et al*. 2017); TreeDist (Smith 2022); and TreeTracer (Hong *et al*. 2026).

We generated collections of random trees in standard Newick format, varying the number of trees (*N*) and tips per tree (*M*), using rmtree from the ape package (Paradis *et al*. 2004) with arguments (*N, M*) and performing 10 replicate runs for each (*N, M*) pair.

For each tool successfully run in our benchmarks we used default parameters to compute unweighted RF distances and embedded the resulting distance matrices in 2D and 3D using PCoA. We assessed the efficiency of the different methods by comparing the programs’ run times and maximum memory requirements, including for the creation of plots of the results.

Snakemake (Köster and Rahmann 2012) pipelines reproducing the benchmarking analysis for each tested library or software are available from our GitHub repository. Unless indicated otherwise, benchmarks were performed on a high-performance computing cluster using AMD EPYC 9455 or AMD EPYC 9555 processors, with each tool allocated 64 GiB of memory for each job.

## 3 Results

### 3.1 Assessment of convergence of Bayesian MCMC tree inference

Bayesian inference of phylogenetic models using MCMC aims for asymptotic convergence of sampled trees to a consistent posterior distribution. We used PEAR as a visual diagnostic tool to assess the convergence of four different BEAST runs, performed with the same starting tree and parameters but different random seeds. In total we analysed 1,001 trees for each run (for a total of 4,004), each with 1,000 tips.

Considering only information from the diagnostic tools suggested by the BEAST guidelines (https://beast.community/), we would conclude that all runs converged (post-burn-in) to the same posterior topology distribution (results not shown). However, when we analysed these runs with PEAR, we observe clear differences in the posterior distributions of the trees from different runs. In Figure 1**A** and Figure 1**B**, we can readily observe the distinct trajectories (labelled 1–3 and L) diverging from their common starting tree (0) during the burn-in period and then converging towards more similar trees. While we expect to see initial stochastic divergence, followed by convergence towards a common posterior distribution, the 3D plot (Figure 1**B**) indicates that each run converges to a distinct region in tree space, and thus to different distributions of tree topologies. No other run converges to the distribution shown by the longest MCMC run (L). This result suggests that we can use PEAR to diagnose a case where the duration of the MCMC sampling process should be increased in order to observe a converged final distribution.

**Figure 1:**
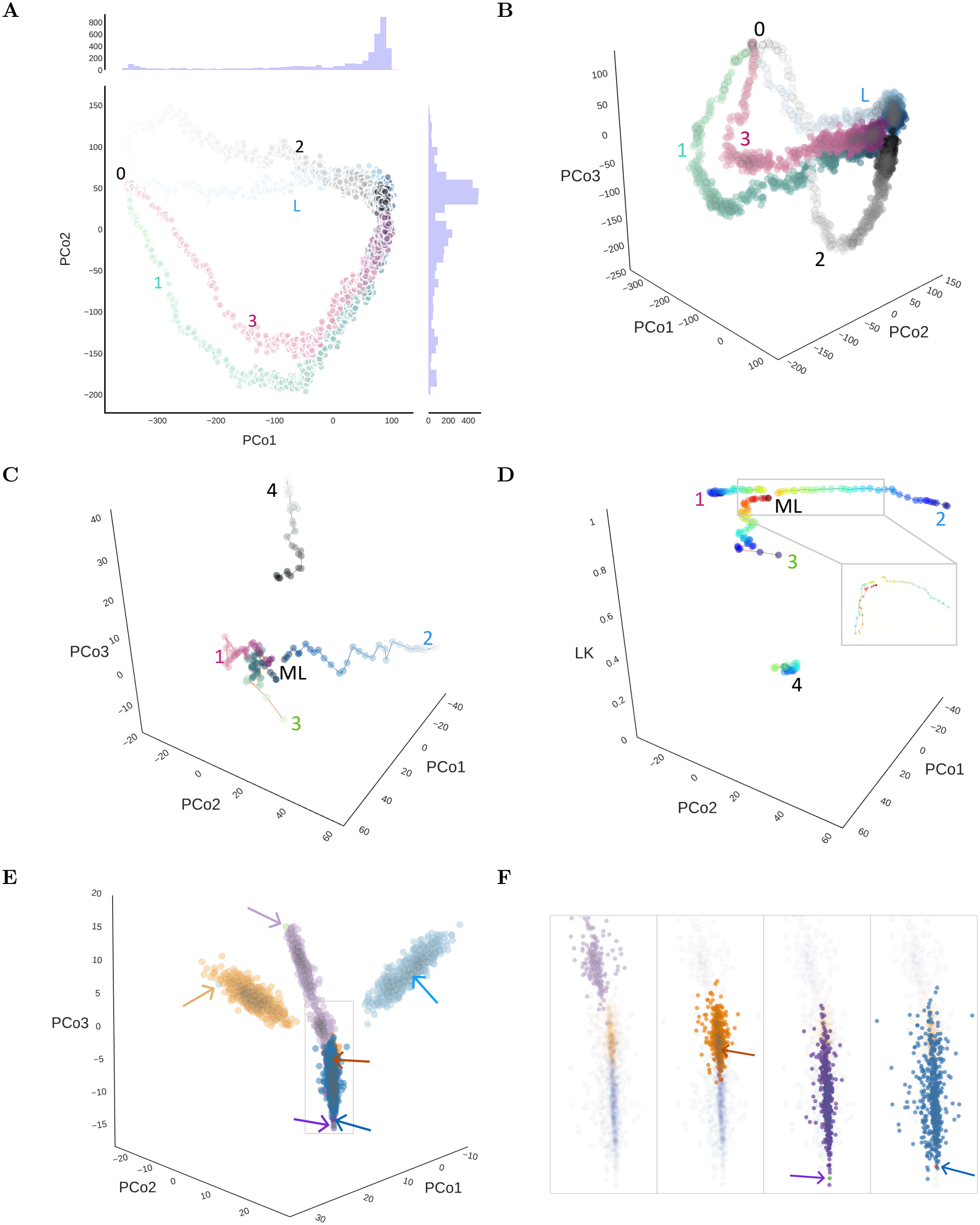
PEAR examples. See main text for full details. **A** and **B** show MCMC trajectories produced with BEAST. Four runs, each with 1,001 tree topologies and denoted 1–3 and L, are indicated with different colours, each with paler shades for the start of each run (labelled 0) and darker shades for the ends. Trees are plotted on (**A**) two PCoA coordinate axes, with marginal densities shown to top and right, and (**B**) three PCoA axes. **C** and **D** show phylogenies produced during four ML analyses using MAPLE, totalling 136 trees. Trajectories in analyses 1–3 converge towards the point labelled ML; trajectory 4 terminates prematurely. In **C**, trees are plotted on three PCoA coordinate axes with colours indicating analyses 1–4, again from paler shades at start to darker at end. In **D**, trees are plotted on two PCoA axes with the *z*-axis showing their log-likelihood values (scaled to range 0–1). Colours indicate sequence of trees within their respective analyses, from blue to red representing 1–47. Inset box zooms in on the region of highest likelihood. **E** and **F** show ‘clouds’ of trees produced during bootstrap analyses of six mammalian genomic loci using RAxML. Trees are coloured according to the different loci they are derived from, with ML trees highlighted with arrows and shown in different colours. **E:** 3,006 trees from 6 loci plotted on three PCoA coordinate axes. **F:** Four zoomed-in views of the boxed region of **E**, where some loci’s bootstrap clouds coincide. Each view highlights the bootstrap cloud for one locus. **Alt text:** Graphical outputs from PEAR, with subfigures labelled A to F, illustrating annotated phylogeny embeddings derived from a variety of collections of evolutionary trees.

### 3.2 Analysis of trajectories of ML searches

Estimated ML trees should attain consistent likelihood scores between multiple inferences, regardless of the initial tree proposed before optimisation. A good initial tree will be one that enables the ML tree to be found quickly, i.e. in a small number of iterations. Using PEAR, we embedded four different trajectories of intermediate trees produced during ML tree search by MAPLE (De Maio *et al*. 2023), starting with a different initial tree each time. From the 3D visual representation in Figure 1**C** it appears that the runs converge from more-dissimilar to more-similar trees: lighter-shaded points at the start of trajectories (near labels 1–4) are at the outside of the plot, and darker-shaded points at the end of trajectories are closer together in the centre of the plot. Trajectories 1–3 converge close to the point labelled ML, but trajectory 4 terminates before reaching this region, highlighting the importance of a good starting tree or multiple runs with different start-points. Here, we believe the inability of MAPLE to consistently find a single global optimal tree may be due to chance homoplasies or the existence of effectively unresolvable short branches in the phylogeny of the SARS-CoV-2 sequences under study. The number of steps needed by each run to reach its best tree, and the ‘directness’ with which it travels along the trajectories illustrated, could also be useful diagnostics for studying the efficiency of tree searches.

Although comparing likelihoods can indicate which trees are better or worse than others, likelihood *per se* does not give any intuition about the trajectory explored by the software, the efficiency of the search (e.g. time spent in different regions of tree space), or the topological dissimilarity of different trees with similar likelihood. Figure 1**D** shows the MAPLE search trees plotted on two PCoA coordinate axes, with their log-likelihoods (normalised to values 0–1 from the lowest to highest among the 136 trees considered) displayed on the *z*-axis. While the likelihood increased as each search progressed (indicated by the blue–red colour scale of points from start towards end of search), trajectory 4 — that with the lowest-likelihood initial tree — was unable to find the higher likelihood values towards which the other searches converged.

### 3.3 Analysis of multiple bootstrap confidence assessments

We used RAxML to estimate the ML tree and 400–600 bootstrap trees for each of six alignments of mammalian protein-coding genomic loci, and visualised them using PEAR. Rather than using bootstrap as a diagnostic on the ML inference from any one locus, in this case our aim was to illustrate the potential of the method to uncover specific arrangements of bootstraps in tree space — whether or not different loci gave rise to inferred trees that were in broad agreement (overlapping bootstrap clouds). Figure 1**E** shows a central cluster (boxed region) of concordant bootstrap trees, with similar location and spread in the embedded tree space. However, points for three of the loci clearly diverge from this cluster. PEAR helps to identify further aspects that might be of interest to users: we note that for some loci the ML tree (highlighted with arrows) lies near the edge of the corresponding bootstrap cloud (a phenomenon we suspect may relate to bootstrap trees containing multifurcations), and that even among the agreeing loci there are some differences in the bootstrap tree distributions in tree space (Figure 1**F**).

The different positions in space might indicate different evolutionary pathways of divergence of specific areas of the genome, for example as a consequence of incomplete lineage sorting (Nichols 2001), unseen processes of protein evolution among mammals, or other possible causes of inconsistent signal (McCarthy *et al*. 2023). PEAR, in this scenario, was able to represent clear and important similarities and differences among the phylogenetic inferences from the loci, depicted without reliance on an explicit clustering algorithm. This indicates the efficacy of the tool to suggest different hypotheses regarding the stability of inferred trees with respect to different proteins or genome regions.

### 3.4 Comparison of PEAR with other software

We assessed whether we could carry out our complete analysis pipeline, i.e. distance computation, embedding, and plotting of trees, with different software and libraries. Among other published tools to perform similar analyses, we were able to evaluate only a small number. We excluded others because documentation was incomplete or missing, they lacked capability to run in an automated manner with large data sets, or because we were unable to install them despite our best efforts. We therefore selected TreeSpace (Jombart *et al*. 2017), RWTY (Warren *et al*. 2017), and TreeDist (Smith 2022) as the only viable alternatives to PEAR.

We analysed and compared the time and computer memory (RAM) required to perform complete analyses of a variety of large, simulated collections of phylogenies using PEAR (v1.2.0), TreeSpace (v1.1.4.4), RWTY (v1.0.3), and TreeDist (v2.15.0). Results are shown in Figure 2. Comparing timings (left), PEAR appears to have a time requirement close to linear in both the number of tips per tree (*M*) and number of trees (*N*). RWTY, TreeDist, and TreeSpace have time requirements that grow much faster in *M* and *N*, and are markedly greater than for PEAR. The only other method that approaches near-linear scaling is TreeDist, which is near-linear in *M* but still 4–5 times slower than PEAR.

**Figure 2:**
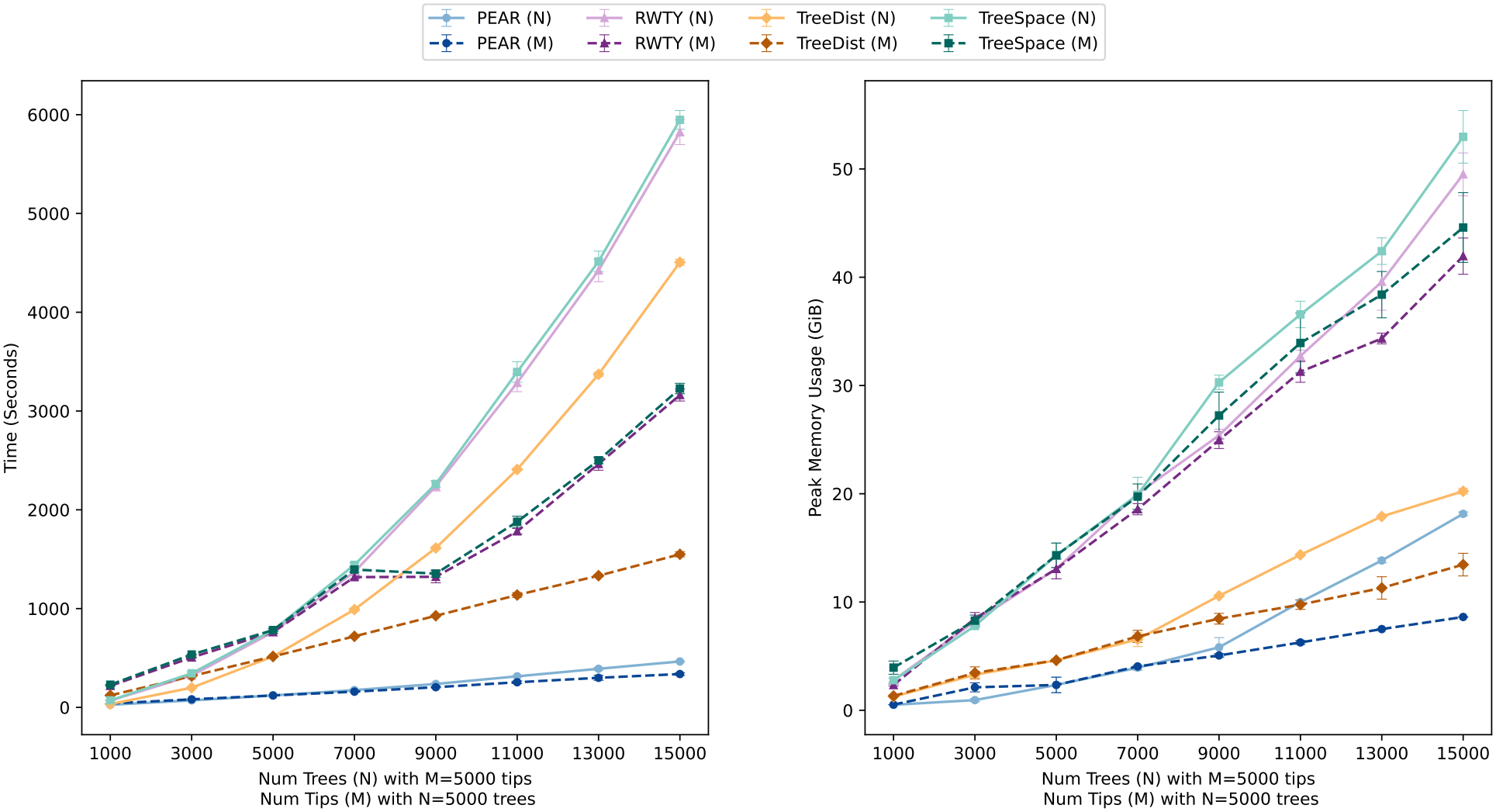
**Time and memory requirements of PEAR, TreeSpace, RWTY, and TreeDist** for various combinations of number of trees (*N*) and number of tips (*M*). Lighter solid lines (labelled ‘N’ in the legend) show values where *N* varies between 1,000 and 15,000, with *M* fixed at 5,000. Darker dashed lines (‘M’) show values where *N* is fixed at 5,000 and *M* varies between 1,000 and 15,000. All points represent means across ten replicates, with error bars indicating *±* one sample standard deviation. **Left:** Run time (in seconds). **Right:** Peak memory usage (in GiB). **Alt text:** Two graphs, showing the time (left) and memory (right) requirements of PEAR, TreeSpace, RWTY, and TreeDist, for a range of values of problem sizes.

All four programs appear to have RAM requirements that grow approximately linearly in *M* and *N* (Figure 2, right). PEAR again requires significantly fewer resources than RWTY and TreeSpace, here by a factor of approximately 4–6 times depending on *N* and *M*, and slightly fewer resources than TreeDist.

In a further illustrative test on a laptop with an Apple M3 Pro processor and 18 GiB of RAM, we used PEAR to calculate an RF distance matrix and perform a PCoA embedding of *N* = 5,000 trees each with *M* = 50,000 tips in 78 minutes; the same analysis took 147 minutes with an Intel Core i7-1355U using 30 GiB RAM. Taken together, our results show the high efficiency of the tools collected in PEAR.

## 4. Discussion

We have shown that PEAR can effectively and efficiently compute distance metrics among large collections of phylogenetic trees, use the results to embed the trees as points in low-dimensional space, and display these embeddings via a set of interactive plotting tools. We know of no other software than PEAR that allows for the automated and rapid completion of all stages of our pipeline for large data sizes. Command-line use of PEAR is designed to be extremely accessible, while still allowing for complex analyses and performing at high speed. The PEAR library permits users to devise more-sophisticated analyses within a Python script. In sum, PEAR allows users to intuitively perform complex and flexible studies of large numbers of potentially large phylogenetic trees, creating the potential for diagnostic and deductive analyses.

Modern phylogenetic studies require rigorous probabilistic and mathematical estimations that aim to produce consistent results. PEAR’s visualisations give a fast method to better understand the results of these, suggest improved algorithms, or uncover possible flaws. Furthermore, visualising the trees in an intuitive (2D or 3D) space, potentially also displaying metadata such as trajectories, likelihood scores, or subset membership, allows insights into the possible flexibility or fragility of evolutionary models under different assumptions or conditions. We have illustrated applications of PEAR with examples assessing MCMC convergence (where existing methods generally consider only continuous-valued parameters and neglect the phylogenetic topology), ML tree searches, and analysis of bootstrap clouds from different loci.

We designed PEAR to provide a robust and comprehensive platform to support research in phylogenetics, with special consideration for computational time and memory economy. In particular, the incorporation of the underlying algorithm of HashRF (Sul and Williams 2007) both outperforms previous methods and expands the size limits of analysable data sets. This is important given the increasing size of modern data sets and the ability of ever-faster computers to consider greater numbers of candidate and credible phylogenetic trees.

For future extensions of PEAR, we foresee integrating further phylogenetic dissimilarity metrics and embedding algorithms and the addition of new plotting tools to improve the interactivity and customisability of the plots. Moreover, given the interest in tree clusters in some applications of the analysis of tree space (Gori *et al*. 2016, Smith 2022), we may integrate clustering algorithms. Nonetheless, the data structures used and results produced by PEAR already allow users to easily incorporate other preferred methods to perform additional steps in their own analyses.

## Acknowledgements

We thank Zsuzsanna Baran for her contributions and data analyses in the early stages of this research.

